# Lifelines or liabilities: The genomic potential of invasive parrots to supplement dwindling native populations

**DOI:** 10.64898/2026.11.26.769563

**Authors:** Arthur F. Sands, Astrid A. Andersson, Geraldine W.X. Lee, Taylor Hains, Leo Joseph, Kerry Reid, Caroline Dingle, Frank E. Rheindt, Juha Merilä

**Affiliations:** Area of Ecology & Biodiversity, School of Biological Sciences, The University of Hong Kong, Hong Kong SAR; Department of Biological Sciences, National University of Singapore, Singapore; Committee on Evolutionary Biology, University of Chicago, Chicago, IL, USA; Negaunee Integrative Research Center, Field Museum of Natural History, Chicago, IL, USA; Australian National Wildlife Collection, CSIRO National Research Collections Australia, Canberra, ACT, Australia; Biology Department, Capilano University, North Vancouver, BC, Canada; Ecological Genetics Research Unit, Faculty of Biological and Environmental Sciences, University of Helsinki, Helsinki, Finland

**Author notes:** Joint last authors (Frank E. Rheindt, Juha Merilä).

**Keywords:** Conservation potential, invasion biology, population genomics, Psittaciformes, wildlife translocations

## Abstract

One conservation strategy for declining species is to supplement native populations with translocated individuals from invasive populations. Genomic data to inform such translocations remains scarce. We used whole-genome resequencing to investigate the conservation potential of invasive parrots. We compare as models an invasive population of Sulphur-crested Cockatoo, *Cacatua galerita*, from Perth and another of the closely related, Yellow-crested Cockatoo, *Cacatua sulphurea*, in Hong Kong. We investigated admixture, population structure, genetic diversity, inbreeding and effective population size (*N_e_*) to assess commonalities across invasive populations and whether such populations can retain suitable genomic integrity for reintroductions into the native range. Contrary to expectations, the invasive Perth *C. galerita* population shows no evidence of admixture between subspecies from its native range or congeners and is consistently assigned to a single subspecies. Its inbreeding and nucleotide diversity levels are comparable to native populations. In contrast, the invasive Hong Kong population of *C. sulphurea* is highly admixed, partially inbred and has a lower estimated *N_e_*. Our findings suggest that invasion success in parrots is not universally driven by hybrid vigour and that some invasive populations may retain high genomic integrity suitable for conservation purposes. Substantial variability among systems highlights the need for case-by-case evaluation. Our results emphasise that decisions to use invasive populations in reintroduction or reinforcement initiatives must be guided by detailed genomic evidence, ensuring that conservation actions support, rather than compromise, the long-term viability of threatened parrots.

## INTRODUCTION

Increasing global rates of species extinction and biodiversity loss, particularly among birds, have prompted urgent calls for innovative conservation strategies. Among these strategies, translocations notably through reintroductions or reinforcements, have emerged as a compelling approach (Ortiz-Catedral et al. 2010, Brightsmith et al. 2024, Comer et al. 2025, Faust et al. 2025, Lewanski et al. 2025). Such efforts encompass attempts to translocate individuals from areas of abundance to bolster dwindling native populations in a manner that facilitates natural ecological processes (Beheregaray et al. 2026). This can especially be a means of boosting genetic diversity and avoiding inbreeding depression often faced by small populations. The concept of translocation in such scenarios has appeal in the context of highly threatened birds, especially parrot species, which are rapidly succumbing to climate change, illegal trade, habitat loss and other anthropogenic pressures (Miskelly & Powlesland 2014, Zein et al. 2017, Cavill et al. 2024, Purchase et al. 2024, Lewanski 2025, Vilarta et al. 2025). Parrots therefore provide excellent test cases for comparing populations that on the one hand are threatened by trade or other factors in their native range, with those that on the other hand have become successful, if not harmful, invaders in other geographic areas (Gibson & Yong 2017, Calzada Preston & Pruett-Jones 2021, Kiacz & Brightsmith 2021).

Reintroducing birds from wild stock rather than from captive stock has often been viewed as the more promising approach (Badia-Boher et al. 2022, Comer et al. 2025, Jin et al. 2026). Wild populations of invasive species, while not necessarily always linked adverse ecological impacts (Richardson et al. 2011), are often shown to do so in their introduced ranges. As such their removal for the reinforcement of declining native populations is often seen as doubly useful by killing or “saving” two birds with one stone (Gibson & Yong 2017). Moreover, invasive populations may serve as valuable gene pools, potentially providing diversity and adaptive traits that could enhance the resilience of threatened populations once reintroduced. This is particularly relevant in cases where genetic rescue could be required for species survival (e.g. Harrisson et al. 2016). However, there are also significant risks associated with this approach. Invasive populations, especially of highly traded parrots with multiple subspecies or evolutionarily significant units (Moritz 1994), seem to be often substantially admixed (Edelaar et al. 2015, Jackson et al. 2015, Russello et al. 2021). Introducing such admixed individuals may lead to the genetic dilution of unique adaptations that have evolved in different native populations and that are critical for their respective longer-term survival. Additionally, from a genetic standpoint, admixed invasive populations may carry traits and behaviours that could disrupt existing ecological relationships. This could lead to competition, increased predation or health issues that may threaten the integrity and viability of native populations (Fitzpatrick et al. 2010, Baker et al. 2014). These factors highlight that decisions to use invasive populations must be guided by thorough ecological and genomic assessments.

Genomics offers unprecedented insights into the biology, genetic diversity and evolutionary dynamics of populations. Whole-genome resequencing (WGR) provides powerful tools to aid conservationists in properly evaluating invasive populations as reservoirs for reintroductions. It can allow for robust assessments of admixture and genomic integrity. A case-in-point is the invasive population of Yellow-crested Cockatoo, *Cacatua sulphurea*, in Hong Kong and the invasive population of Sulphur-crested Cockatoo, *Cacatua galerita*, from Perth and the city’s immediate surroundings in south-western Australia (hereafter referred to as the invasive Perth *C. galerita* population) which both may be attractive for translocation efforts should needs require.

*Cacatua sulphurea*, in particular, is critically endangered in the wild as a result of trade and high demand from the pet industry, with approximately 1500–2000 individuals left in their native habitats, spread between three to four subspecies on Wallacean islands in the eastern Indonesian Archipelago (Cahill et al. 2006, Andersson et al. 2025). The invasive population in Hong Kong, introduced from around the 1960s and estimated to number approximately 200 individuals (i.e. ∼10% of the current global population; Andersson et al. 2026), could serve as a vital reservoir for reintroductions in the near future. However, recent assessments have indicated that many individuals of this Hong Kong population are admixed among subspecies and/or are highly inbred (Andersson et al. 2026). This could pose increased risks if Hong Kong individuals were blindly used for supplementing native populations.

In contrast, *C. galerita* is not threatened, but native populations in some areas are in decline (BirdLife International 2018). Little is known of the origin of the invasive Perth *C. galerita* population other than that it was possibly introduced from the “north” (Waldon 1973) or from caged escapees prior to 1935, and was estimated to number around 200–300 individuals by 2001 (DAFWA 2001, Moon 2013, Rogers & Kark 2021). *Cacatua galerita* has two subspecies (*C. g. galerita* and *C. g. fitzroyi*), both of which naturally occur elsewhere in Australia (Sands et al. 2024). Moreover, at least two species of corellas that are closely related and known to hybridize with *C. galerita* are also present in and around Perth (Rowley & Boesman 2020, Rowley et al. 2020a, 2020b). This raises the possibility that the genomic integrity of this invasive Perth population may be similarly compromised as in the case of the Hong Kong *C. sulphurea* population, though we know of no genetic data supporting this hypothesis.

Studies on invasive Rose-ringed Parakeet (*Psittacula krameri*; Jackson et al. 2015) and Monk Parakeet (*Myiopsitta monachus*; Edelaar et al. 2015), two highly traded and globally invasive species, have also found little evidence that their invasive populations represent suitable conservation reservoirs. Consequently, it remains unclear how frequently, if at all, invasive populations could retain conservation value for native-range recovery efforts when multiple subspecies or closely related hybridizing species may be involved.

In this study we use WGR data to comparatively assess admixture, nucleotide diversity (π), inbreeding, effective population size (*N_e_*), phylogenetic relationships and mitochondrial signatures of these two model invasive parrot populations – Perth *C. galerita* and Hong Kong *C. sulphurea* – as they share a close systematic relationship and similar invasion history, ecology and population size, which helps to mitigate compounding factors. Results for invasive *C. sulphurea* are derived from Andersson et al. (2026), while results for *C. galerita* are newly derived here.

As a working hypothesis, we expect that the invasive Perth *C. galerita* should show comparable magnitudes of admixture and inbreeding, as well as similar patterns of population structure and demographic signatures to the Hong Kong population of *C. sulphurea*, for three reasons: (1) Both species have been traded for many decades and are accessible in aviculture (Cameron 2007, Dalton 2014, Mulawka 2014, Dalton et al. 2018); (2) both are polytypic (i.e. with multiple subspecies; Sands et al. 2024, Andersson et al. 2025); and (3) both are known in exceptional circumstances to hybridise with other traded congeners and/or close relatives (Rowley et al. 2020a, 2024). For greater contextualisation, close *Cacatua* allies, as well as native populations and subspecies representatives of *C. galerita* are integrated into analyses as reference points.

This approach has a range of potential conservation outcomes. For example, if the Perth invasive population of *C. galerita* suffers from elevated inbreeding or admixture, we might suggest that invasive populations of parrots in general – where multiple subspecies or hybridizing close relatives exist – hold little promise in conservation efforts of declining native populations. By inferring population structure, the magnitude of admixture, as well as levels of inbreeding, genetic diversity and *N_e_* between successfully established non-native parrot populations, we hope to provide recommendations and guidance to conservationists contemplating reintroductions of invasive populations into native ranges.

## METHODS

### Sampling, hDNA extraction and sequencing

Thirteen toepad samples, collected over the last 47 years from the invasive Perth *C. galerita* population, were obtained from between the Australian National Wildlife Collection (ANWC) and the Western Australian Museum (WAM; Fig. 1a,b, Table S1). Historical DNA (hDNA) was extracted in a specialised facility designed for low-yield samples at the National University of Singapore (NUS), following previously published protocols (see Sands et al. 2026 and references therein). Library preparation was performed in-house using a NEB Next Ultra II kit (New England BioLabs; Ipswich, USA), after which whole-genome resequencing was conducted on an Illumina NovaSeq platform at Macrogen (Seoul, South Korea) to a target depth of ∼20× coverage.

**Figure 1.**
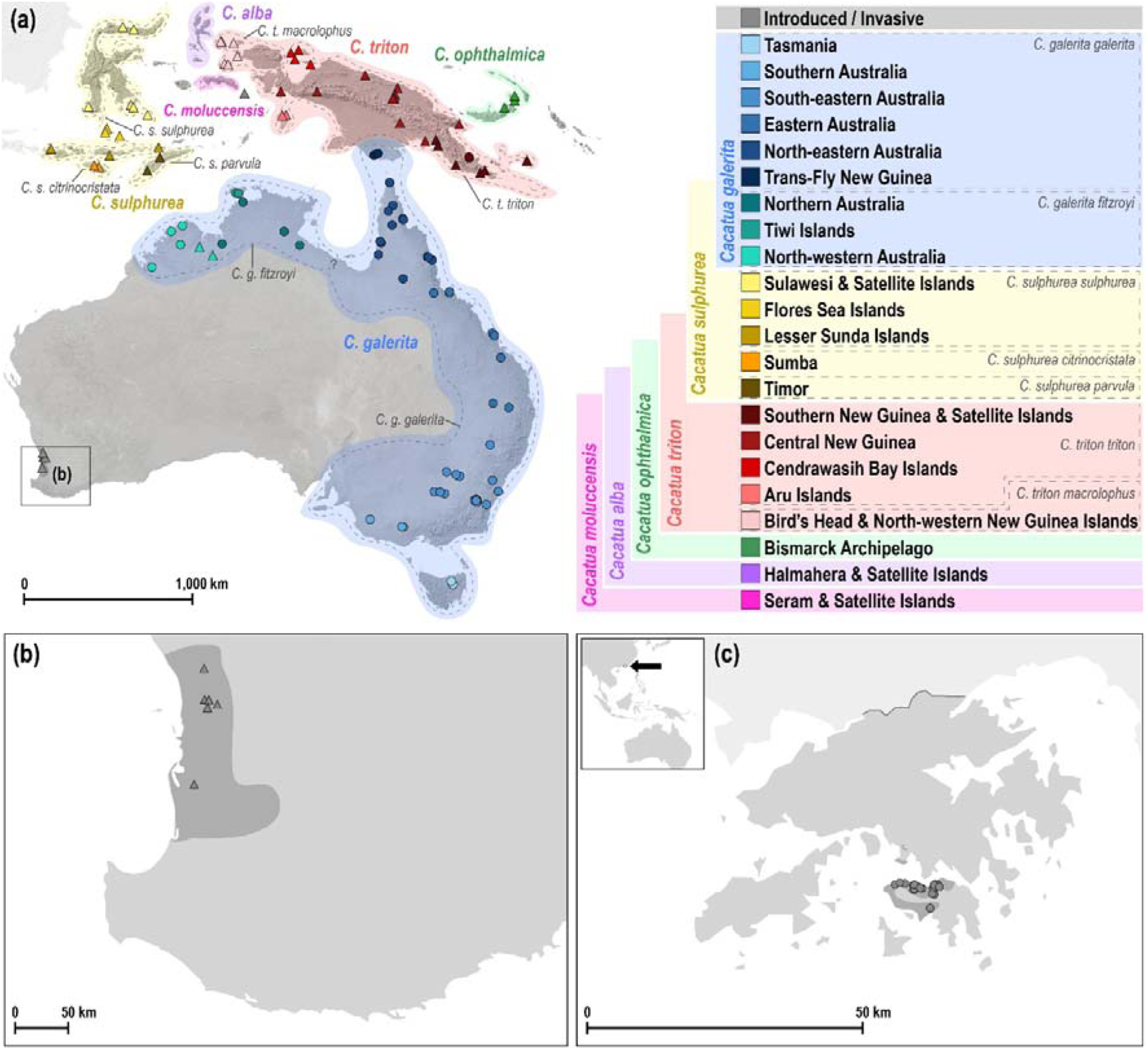
Distribution maps of specimens used in the current study. (a) A map of the full composition of sample localities from closely related *Cacatua* spp. used in the current study from across their native ranges (colour shaded and labelled according to the key), including *C. galerita* from their invasive range in and around Perth in south-western Australia (grey shaded according to the key). Subspecies designates of species are encircled in dashed grey lines and labelled accordingly. (b) An enhanced map of sampling localities of the invasive Perth *C. galerita* population in south-western Australia with the geographic range of the invasive population similarly shaded. (c) A distribution map of the sampling localities of invasive Hong Kong *C. sulphurea* (with the occurrence range also shaded), as taken from Andersson et al. 2026 and used herein as a comparative example – An insert is also given to denote the global position of Hong Kong. For all maps a scale bar is given. Circular points reflect samples derived from fresh tissue, triangular points reflect toepad material.

To infer the ancestry and conservation relevance of this invasive Perth *C. galerita* population, the newly generated whole-genome resequencing dataset was combined with data from 154 *Cacatua* specimens from Sands et al. (2026; Fig. 1a, Table S1). This provided comparative reference points for congeners, as well as native populations from the two subspecies of *C. galerita*.

### hDNA processing

Processing of hDNA was conducted following Sands et al. (2026). Raw reads were screened for contamination using FastQScreen 0.11.9 (Wingett & Andrews 2018) and only reads mapping uniquely to the reference genomes were retained. Adapter sequences were then removed using AdapterRemoval 2.3.3 (Schubert et al. 2016). Mate pairs were repaired using BBTools 39.06 (Bushnell 2014; repair.sh) and reads were aligned to both a chromosome-level reference genome of the Citron-crested Cockatoo (*C. sulphurea citrinocristata*; GenBank accession no. TO BE ADDED; see Sands et al. 2026) and a mitochondrial genome of *C. galerita* (*C. galerita galerita*; see Sands et al. 2026) using Burrows-Wheeler Aligner (BWA mem 0.7.18; Li & Durbin 2010).

Aligned reads were subsequently merged, sorted, assigned read group information, deduplicated and indexed using a combination of Picard 3.1.1 (broadinstitute.github.io/picard) and SAMtools 1.21 (Li et al. 2009, Danecek et al. 2021). *Post-mortem* damage patterns were assessed and rescaled using mapDamage 2.2.2 (Jónsson et al. 2013). Alignment files were further evaluated using Qualimap 2 (Okonechnikov et al. 2016), where trimming of 15–20 base pairs (bp) from read termini was found to be sufficient to reduce degradation effects in most samples.

For autosomal datasets, samples were downsampled to 2× and 5× coverage using the Picard 3.1.1 ‘DownsampleSam’ function to be able to merge data with Sands et al. (2026) and minimise any potential batch effect challenges. Samples with less <5× coverage were excluded from the latter dataset (Table S1). In exception, diversity, inbreeding and *N_e_* analyses only made use of samples exceeding 5× and were retained at their original coverage (Table S1). Analyses were restricted to autosomes using the SAMtools 1.21 ‘view’ function. Single nucleotide polymorphisms (SNPs) and 1D site frequency spectra (SFS) were called from BAM files using ANGSD 0.940 (Korneliussen et al. 2014) with slight parameter modifications based on the subset of data used or the specific downstream analysis being conducted. Such parameter modifications primarily included adjustments to minor allele frequency (MAF) filtering, read trimming and minimum number of individuals (github.com/AFSands). The calculations of autosomal π were performed directly from ANGSD 0.940 1D SFS outputs. Linkage disequilibrium filtering was otherwise conducted on ANGSD 0.940 outputs using Plink 1.90 (Chang et al. 2015) for all other analyses to ensure independence among loci (window size = 50 kb, step size/variant count = 5, *r^2^* threshold = 0.2).

Separately, mitochondrial genotypes for all protein-coding genes were called under both stringent and lenient conditions in ANGSD 0.940 as per the methods described by Sands et al. (2026), after which sequences were aligned, trimmed, curated and concatenated in Geneious 10.2.6 (Biomatters Ltd.; geneious.com).

### Assessing admixture

To visualise patterns of shared ancestry and assess contributions of allele sharing, admixture analyses were conducted on the downsampled 5×-derived autosomal SNP dataset. Signatures were analysed with ADMIXTURE 1.3 (Alexander et al. 2009) using Plink 1.90 outputs after the LD pruning.

To account for uneven sampling across taxa or regions, admixture analyses were performed using reduced datasets in which a subset of up to three individuals per taxon or region were randomly selected. As the invasive Perth *C. galerita* are represented by 10 samples at 5× coverage, assessments were carried out with invasive specimens broken down into four randomised groups of 2–3 individuals. The ancestry profile of the Perth invasive specimens from each group were first determined against a full composition of reference taxa (Group 1 = 776,349 SNPs; Group 2 = 794,270 SNPs; Group 3 = 777,726 SNPs; Group 4 = 765,455 SNPs). The results were then reassessed, removing singleton references, to ensure robustness (Group 1 = 257,324 SNPs; Group 2 = 260,981 SNPs; Group 3 = 241,333 SNPs; Group 4 = 238,486 SNPs). Based on outcomes of these two assessments above, we tested ancestry fractions of these Perth invasive specimens against regional populations from only the contributing species detected. (Group 1 = 643,877 SNPs; Group 2 = 652,765 SNPs; Group 3 = 628,538 SNPs; Group 4 = 622,082 SNPs). For each scenario the number of clusters (*K*) was set to that expected (*K*_E_) based on the results reported in Sands et al. (2024, 2026). Additionally, *K*_E_+1 was also considered to rule out contributions of ghost lineages (i.e. unincorporated taxa) to the ancestry of Perth invasive specimens. Ten replicates for both *K*_E_ and *K*_E_+1 were run for each group in each scenario to ensure greater accuracy of the results.

The most credible *K* (i.e. *K*\*) was assessed by means of the lowest cross-validation (c.v.) error. We averaged c.v. errors across all replicates from each of the four groups for *K*_E_ and *K*_E_+1, respectively, to determine which of the two reflected *K*\*. Thereafter, we plotted the majority admixture pattern that emerged across replicates among groups to allow for comparison. In one analysis (i.e. that containing all reference taxa, including singletons), no common pattern could be found in any replicates from among the four randomised groups. In this case, we instead adopted the admixture pattern of the replicate with the lowest c.v. error among all 40 replicates of *K*\*. For the other three groups (i.e. those not containing this replicate), we plotted the proportions of ancestry for each individual based on the most common clustering pattern of the specific invasive specimen towards the reference taxa from among the 10 group replicates.

### Ordination analyses

Ordination analyses were conducted to further assess the genetic affinities, relationships and potential origins of the invasive Perth *C. galerita* individuals. Genomic principal component analyses (PCAs) were run using Plink 2.0 (Chang et al. 2015) on both the 2× (*n* = 165; SNPs = 16,253) and a subset of the 5× (*n* = 95; SNPs = 30,155) WGR autosomal datasets. Additionally, phylogenomic relationships were inferred on the full 5× dataset (*n* = 118; SNPs = 2,975,891) using 10,000 bootstrap replicates of the maximum likelihood method with the GTR+ASC best-fit model applied. This tree was constructed in IQ-TREE 2.2.0.3 (Minh et al. 2020) with the exclusion of singletons to improve the reliability of inferences.

Mitochondrial sequences were also analysed through ordination to further assess if original maternal lineages may differ from the predominant autosomal SNP signatures. A haplotype network based on the concatenation of all mtDNA protein coding gene sequences was generated using PopART 1.7 (Leigh & Bryant 2015), implementing the TCS algorithm (Clement et al. 2000).

### Assessing diversity and inbreeding

Nucleotide diversity (π) was calculated across the Perth invasive *C. galerita* samples on the basis of 1D SFS ANGSD 0.940 outputs for each specimen independently using the un-downsampled data and run through an R script developed by Momigliano et al. (2021; available at github.com/Nopaoli/Demographic-Modeling/tree/master/Diversity_fromSFS). Moreover, proportions of runs of homozygosity (ROH) in the genomes (*F_ROH_*) and coefficients of inbreeding (*F*) were calculated from 66,883 SNPs, through Plink 1.90, applying the setting from Andersson et al. (2026; --allow-extra-chr --het --homozyg-kb 100 --homozyg-window-snp 25 --homozyg-window-threshold 0.05 --homozyg-window-het 2 --homozyg-density 50 --homozyg-window-missing 5 --homozyg-het 750). Higher or more positive *F_ROH_* and *F* values are indicative of greater homozygosity and thus greater inbreeding.

Finally, these same analyses were also run for a subset of native *C. galerita galerita* from the Canberra and its immediate surroundings, south-eastern Australia (*n* = 13; SNPs = 108,570) as a reference for a native population covering a similar geographic area (hereafter referred to as the Canberra *C. galerita galerita* population). Additionally, we compared these with the results generated by Andersson et al. (2026) for the invasive Hong Kong *C. sulphurea* (see ‘Comparisons with existing research’ below). To test for significant differences between the three populations (i.e. Perth, Hong Kong and Canberra) for all indices, we ran a normality assessment using a Kruskal-Wallis test (Kruskal & Wallis 1952) with a *post-hoc* Dunn’s test (Dunn 1964) on an online platform (www.statskingdom.com), with a Holm’s sequential Bonferroni correction of *p*-values. Kruskal-Wallis tests were chosen due to the irregular distribution of at least one population per index.

### Estimating effective population size

CurrentNe2 (Santiago et al. 2025) was used to calculate the contemporary *N_e_* for the Perth invasive *C. galerita* samples. The index reflects the number of individuals genetically contributing to the population. Given estimations of *N_e_* may vary depending on the monogamy of the taxa, five independent runs using different proportions of monogamy (i.e. 0%, 25%, 50%, 75% and 100%) were conducted. Calculations utilised a Plink 1.90 outputted variant call format (vcf) file of the same set of 66,883 SNPs as for *F_ROH_* and *F*.

### Comparison with existing research

To compare population genomic signatures of invasive parrot populations, the Perth *C. galerita* population assessed herein was plotted alongside recently published results for Hong Kong *C. sulphurea* (Fig. 1c, Table S1; Andersson et al. 2026). For robust comparability, wherever possible, the same software packages and/or implemented equivalent analytical settings to Andersson et al. (2026) were used. Specifically, PCAs, admixture assessments, π, *F*, *F_ROH_* and estimations of *N_e_* from that study were shown alongside our newly derived results. Additionally, mtDNA haplotypes called from Hong Kong *C. sulphurea* invasives are included in the haplotype network presented herein for more robust visual comparisons of the two populations.

## RESULTS

### Admixture assessments

Invasive Perth *C. galerita* clustered exclusively with native *C. galerita galerita* populations from Australia (Fig. 2a,b). There were no indications of allele sharing with any other taxa in the invasive Perth *C. galerita*, irrespective of weighting by region or taxonomic affiliation (Fig. 2a–c). Contrastingly, *C. sulphurea* shows varying levels of admixture among invasive Hong Kong *C. sulphurea* in respect to native reference taxa compared therein (Fig. 2d–f; SNPs = 6,024; Andersson et al. 2026).

**Figure 2.**
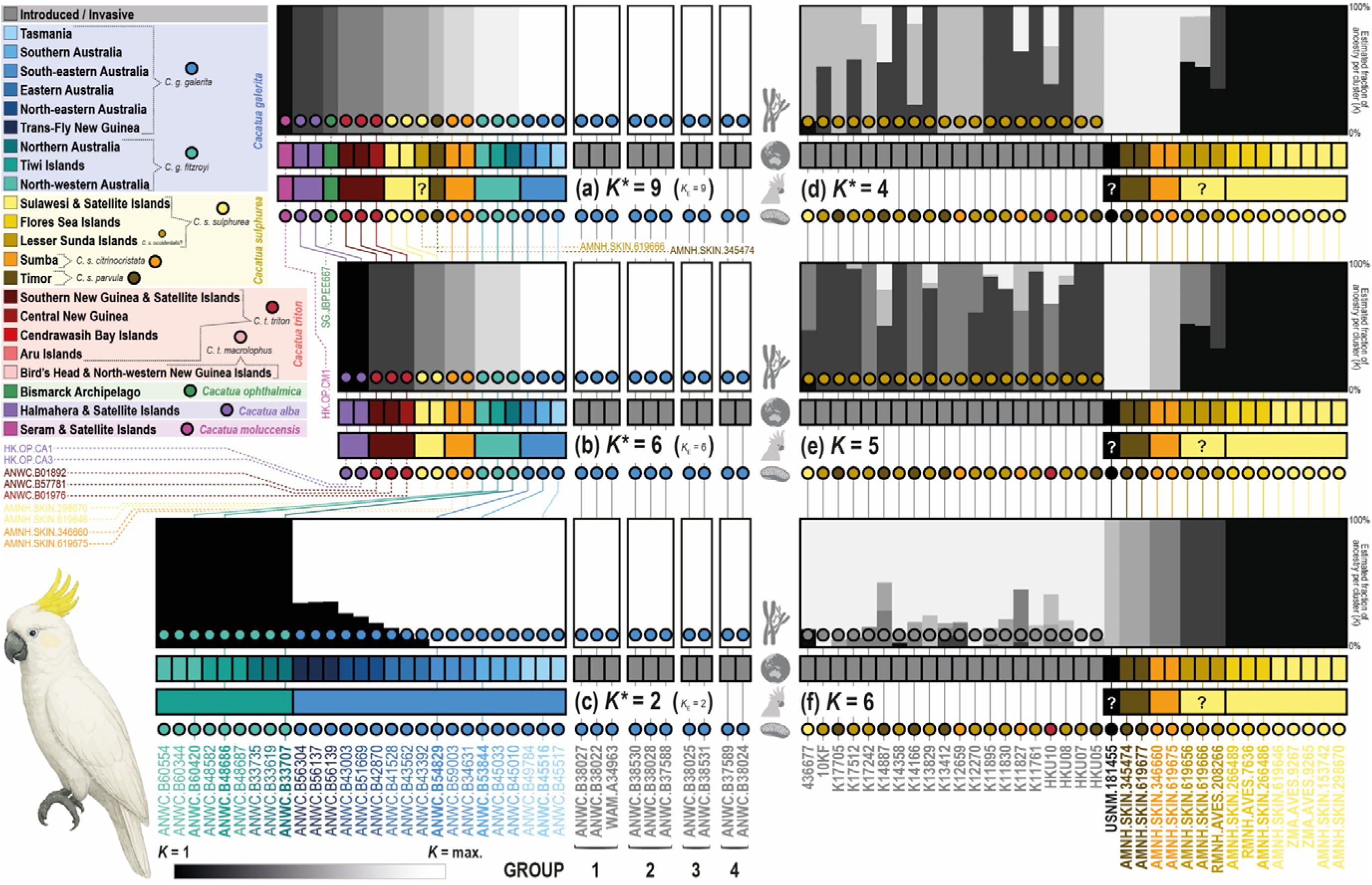
Admixture comparisons between the invasive Perth *C. galerita* population and the invasive *C. sulphurea* Hong Kong population. (a) Autosomal SNP-based admixture plots reflecting genomic associations of the randomised groups of invasive individuals from the Perth *C. galerita* population, compared to all reference taxa. (b) Reassessment of Fig. 2a, with taxa reflected by singletons excluded, confirming a genomic association of invasive Perth specimens with *C. galerita galerita*. (c) Autosomal SNP-based admixture plots comparing invasive Perth individuals with native geographic populations *C. g. galerita* and *C. g. fitzroyi*. (d–f) Admixture plots under *K* = 4 to *K* = 6 for invasive Hong Kong *C. sulphurea* compared with native range reference *C. sulphurea*, as taken from Andersson et al. (2026). All admixture plots are given with clusters depicted in grey scale. Asterisks denote plots based on the most credible *K*-values (i.e. *K*\*). Within plots, small coloured dots reflect the dominant genomic contribution compared to reference taxa. Coloured bars below plots reflect geographic associations based on sampling locality (globe icon) and taxon affiliations (cockatoo icon) of individuals. Mitochondrial associations of specimens are given as coloured dots below these bars (mitochondrion icon) and have been coloured based on taxon affiliations. Font colours of voucher numbers reflect those given in the keys.

Mitochondrial DNA haplotypes are consistent with the autosomal admixture assessments (Fig. 3). Invasive Perth *C. galerita* possessed 12 haplotypes, all clustering with those expected from a single subspecies, *C. g. galerita*. In contrast, Hong Kong *C. sulphurea* were characterized by seven haplotypes belonging to at least three subspecies clusters of *C. sulphurea*, in addition to an mtDNA haplotype belonging to another congener (i.e. *C. triton*; Fig. 3). Moreover, in some instances, mtDNA haplotypes of invasive *C. sulphurea* did not correspond to their dominant genomic taxon affinity as reflected in admixture assessments (Fig. 2d–f).

**Figure 3.**
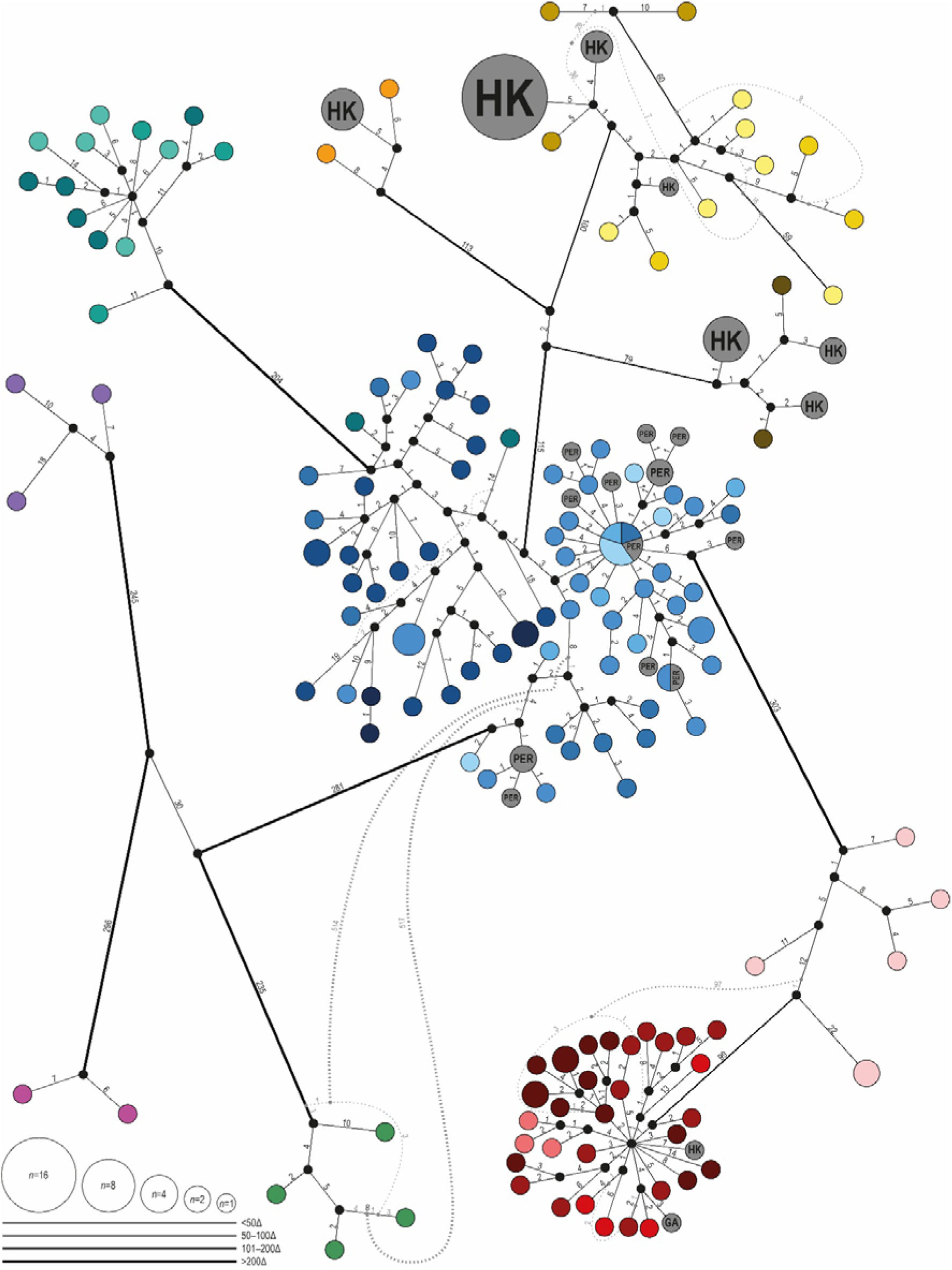
A parsimonious haplotype network of an alignment of all protein coding mtDNA gene sequences (11,402 bp) following the TCS approach for all sampled members of the genus *Cacatua* used in this study. Haplotype circles are scaled according to the key herein and coloured according taxa and geographic origins as presented in the keys of Figures 1 and 2. Missing haplotypes are reflected by black dots and mutational differences between haplotypes are denoted by numbers along branches. Branches have been logarithmically scaled following *l* = 10√*n*_Δ_ and weighted according to the key. Alternative relationships are shown by unscaled grey dashed branches and dots. Haplotypes reflecting invasive or introduced specimens (dark grey) are additionally labelled PER (Perth), HK (Hong Kong) and GA (Gorong Archipelago) to differentiate their population affinity.

### Population structure and phylogenomic relationships

The PCAs generated with the 2× and 5× coverage datasets both clustered all invasive Perth *C. galerita* individuals with *C. g. galerita* from its native distribution range (Fig. 4a,b). The majority of individuals tended to cluster with samples from more southerly regions in particular. This was reflected in the ML phylogeny (Fig. 4f), as well as the haplotype network as conveyed above (Fig. 3). In these analyses, all invasive individuals showed the closest relationships to individuals from Tasmania, southern Australia and south-eastern Australia (Figs 3 & 4b). By comparison (Fig. 4e; SNPs = 6,024), invasive Hong Kong *C. sulphurea* formed a unique cluster positioned in the PCA space interspersed between multiple native *C. sulphurea* subspecies (per Andersson et al. 2026).

**Figure 4.**
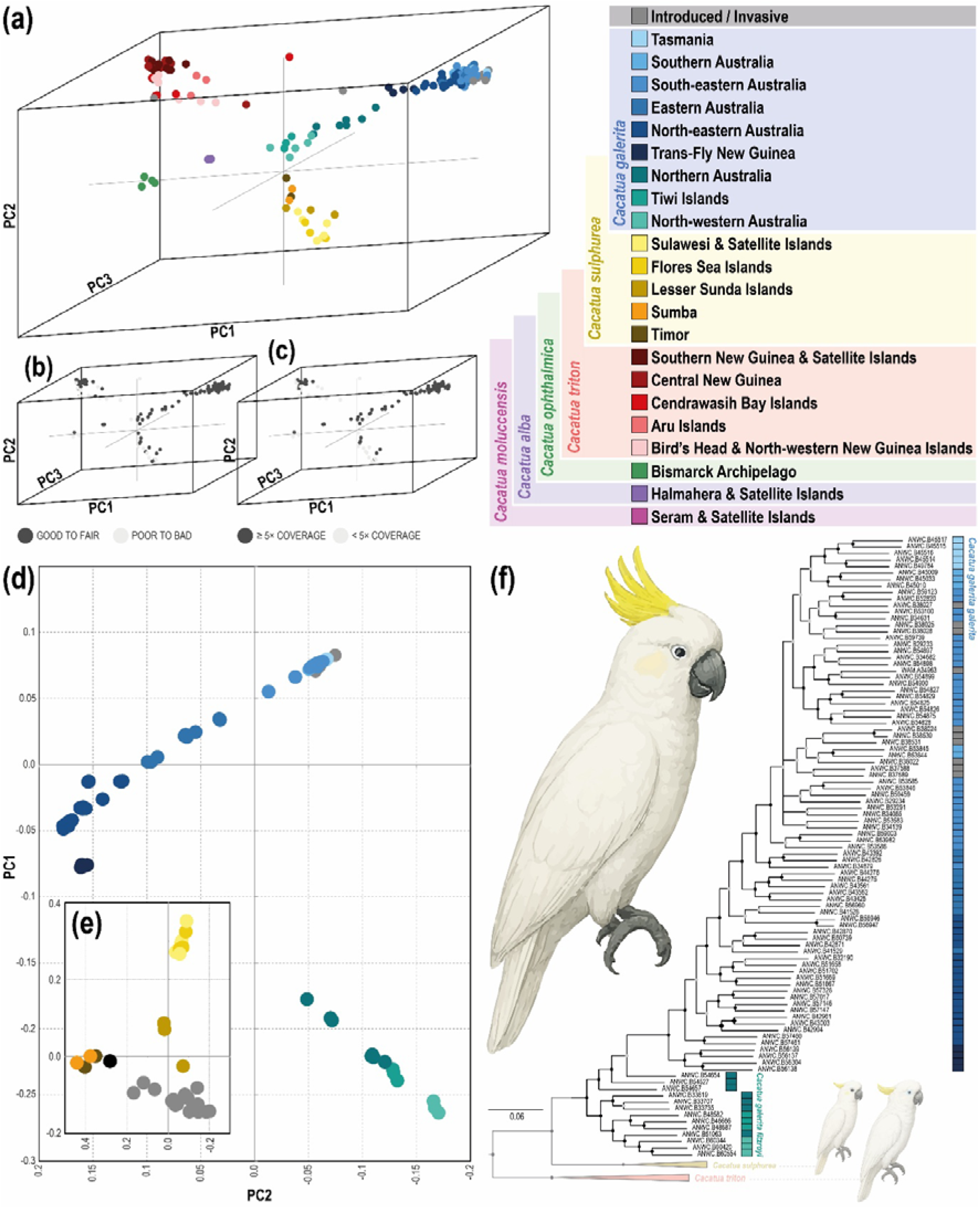
Ordination analyses. (a) A 3D principal component analysis (PCA) of closely related *Cacatua* species and invasive individuals from the Perth population based on ≤ 2× coverage data irrespective of quality (*n* = 165; SNPs = 16,253). Replicates of this PCA, shaded according to MapDamage 2.2.2 quality (b) and original coverage (c) are also shown. (d) A 2D PCA based on a subset of 5× coverage Perth invasive and native samples of *C. galerita* where lower quality and coverage samples from (a) have been pruned (*n* = 95; SNPs = 30,155). (e) A 2D PCA of Hong Kong invasive *C. sulphurea* taken from Andersson et al. (2026; see Fig. S2 therein) as used for comparison. (f) Maximum likelihood phylogeny of higher-quality and higher-coverage invasive (Perth) individuals and native populations of *C. galerita* constructed in IQTree 2.2.0.3 based on 2,975,891 SNPs and rooted with *C. sulphurea* and *C. tritron* outgroups (*n* = 118; bootstraps = 10,000). Black and grey dots at nodes reflect BS support of ≥ 60 and < 60 respectively. Barring (b) and (c), colours used in all subfigures reflect the geographic origin or association of specimens as indicated in the key (top right).

### Nucleotide diversity and inbreeding

Nucleotide diversity (π) did not differ significantly overall between the Perth, Hong Kong and Canberra populations (Kruskal–Wallis test: *H* = 4.804, *df* = 2, *p* = 0.091). Additionally, there were no deviations among pairwise comparisons after *p*-values were corrected (*p* ≥ 0.05). Nonetheless, autosomal π was slightly higher in invasive Perth *C. galerita* than in the native comparative, *C. galerita galerita*, population from Canberra (Fig. 5a; median π = 1.711×10^-3^ vs 1.544×10^-3^, mean π = 1.728×10^-3^ vs 1.518×10^-3^). Median autosomal π was also slightly higher for invasive Perth *C. galerita* than in the invasive Hong Kong *C. sulphurea* population (median π = 1.691×10^-3^), but the latter showed greater variability and overlap in π results with both the Perth and Canberra populations (Fig. 5a; mean π = 1.659×10^-3^).

**Figure 5.**
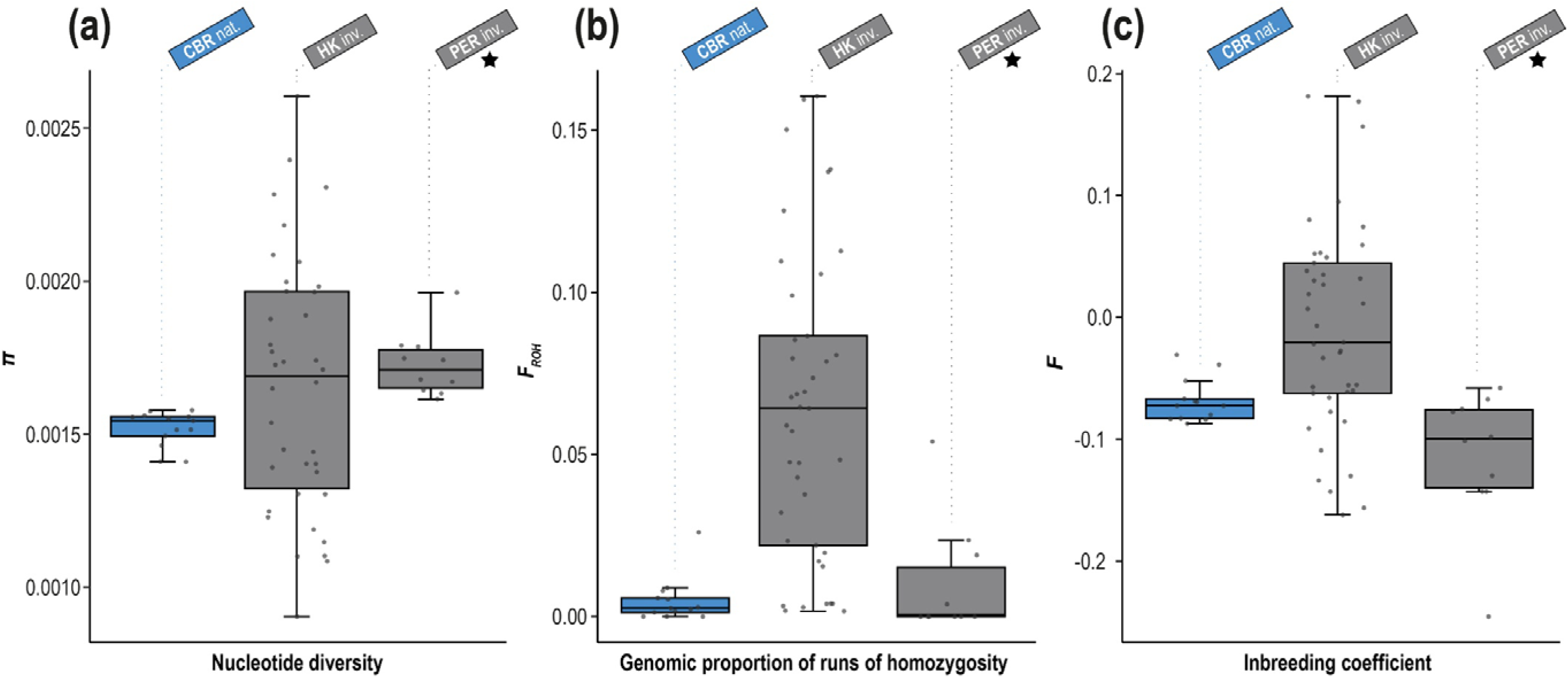
Inbreeding and diversity indices for the invasive Perth *C. galerita* (PER inv.; labels marked with stars) as compared to native *C. galerita galerita* from Canberra and its immediate surroundings in south-eastern Australia (CBR nat.) and invasive Hong Kong *C. sulphurea* (HK inv.; Andersson et al. 2026). (a) nucleotide diversity, π; (b) proportions of runs of homozygosity in the genome, *F_ROH_*; (c) inbreeding coefficient, *F*.

Conversely, the *F_ROH_* and *F* results showed overall significant differences among the three populations (Kruskal–Wallis test: *F_ROH_*, *H* = 28.452, *df* = 2, *p* <0.05; *F*, *H* = 16.875, *df* = 2, *p* <0.05). However, when narrowly comparing the invasive and native *C. galerita* populations from Perth and Canberra respectively, no significant differences were detected (*p* ≥ 0.05 for pairwise comparison). Both populations showed relatively low proportions of homozygosity and thus negligible indications of inbreeding (Fig. 5b,c; median *F_ROH_* = 0.000 and 0.003, mean *F_ROH_* = 0.010 and 0.005; median *F* = −0.100 and −0.072, mean *F* = −0.114 and −0.068). However, the invasive *C. sulphurea* of Hong Kong differed significantly from both *C. galerita* populations (*p* ≥ 0.05 among pairwise comparisons). Many Hong Kong individuals emerge with higher *F_ROH_* and *F* values reflecting greater inbreeding in this population (Fig. 5b,c; median *F_ROH_* = 0.064, mean *F_ROH_*= 0.064; median *F* = −0.020, mean *F* = 0.010).

### Effective population size

The estimated *N_e_* for the invasive Perth *C. galerita* population ranged from 177.24 (90% CI: 68.50–458.66; 0% monogamy) to 342.46 (90% CI: 101.86–1151.32; 100% monogamy). This reflects ∼50.64%–97.71% of the rough census population (*N_c_*; *N_c_* = ±350). In the invasive Hong Kong *C. sulphurea* population, a lower current *N_e_* was estimated of approximately 27.88 (90% CI: 24.52–31.69), reflecting a reduced *N_e_*:*N_c_* ratio of ∼13.94% (*N_c_* = ±200; Andersson et al. 2026). Importantly, values for the invasive Hong Kong *C. sulphurea* were only estimated under no monogamy (Andersson et al. 2026), which would correspond with the lower bound estimated of the Perth *C. galerita*.

## DISCUSSION

In the invasive Perth *C. galerita* population from south-western Australia we expected to see the same patterns as observed in invasive Hong Kong *C. sulphurea* (Andersson et al. 2026): Evidence of inbreeding in one respect and a high magnitude of admixture (inflating the nucleotide diversity) in another. However, our results demonstrate that the invasive Perth *C. galerita* shows no detectable admixture (Fig. 2a–c). This outcome was unexpected because the population has been established for many decades against a backdrop of extensive historical trade in *Cacatua* (Cameron 2007, Dalton 2014, Attenborough 2018, Cardador et al. 2021) and because of the known hybridisation potential among closely related cockatoos (Rowley & Boesman 2020, Rowley et al. 2020a, 2020b, 2024, 2025). South-western Australia hosts two other cockatoo species that have been shown to hybridize with *C. galerita* (e.g. Little Corella and Long-billed Corella; eBird, www.ebird.org), which renders a lack of hybridization signal in the invasive Perth *C. galerita* particularly surprising. All Perth individuals were consistently assigned to a single subspecies (*C. g. galerita*) across autosomal and mitochondrial analyses (Figs 2–4). Our results also show slightly increased π and lower runs of homozygosity in the invasive Perth *C. galerita* population when compared to the native Canberra population (Fig. 5). In addition to these results, high mtDNA haplotypic diversity in Perth that could be linked to a single subspecies, suggests the possibility of multiple introductions or a diverse founding population. Our results indicate these introductions likely originate from diverse locations across a nonetheless relatively restricted part of the nominate subspecies’ *C. g. galerita* distribution range in southern and south-eastern Australia and Tasmania. These findings contrast with the population-genetic structure of the invasive Hong Kong *C. sulphurea*, in which contributions from multiple subspecies and even one other closely related species were identified (Andersson et al. 2026). The Hong Kong population is also characterized by overall higher levels of inbreeding, with some individuals being more inbred than others, and a lower effective population size (Andersson et al. 2026). This indicates fundamentally different invasion histories between the two systems.

The lack of admixture, in conjunction with increased π and *N_e_* and reduced inbreeding, in the invasive Perth population of *C. galerita* as compared with the invasive Hong Kong *C. sulphurea* suggests that invasion success in parrots is not universally dependent on hybrid vigour or genomic mixing. Indeed, there are multiple other external factors that contribute to invasion success in non-native environments. These include the availability of and competition for feeding and nesting resources, climate suitability, pathogen immunity and trapping pressure, to name a few, which are not measured here. Our results suggest that propagule pressure from a relatively homogeneous source population may be sufficient to establish and sustain invasive populations under suitable ecological conditions. Those conditions would include whether closely related species are or are not present in the invasive *versus* native distribution ranges. In this context, invasion success may be driven more by ecological compatibility and life-history traits, such as behavioural flexibility and generalist feeding strategies, than by enhanced genetic diversity through admixture of differing taxa (i.e. subspecies or higher).

From a conservation perspective, these findings have important implications for the use of invasive populations as reservoirs for reintroduction. The genomic integrity observed in the invasive Perth *C. galerita* contrasts favourably with the admixed and partially inbred invasive Hong Kong *C. sulphurea* population (Andersson et al. 2026), as well as some invasive populations of other parrots under study, such as Rose-ringed and Monk parakeets (Edelaar et al. 2015, Jackson et al. 2015). This suggests that not all invasive populations seem to undergo similar invasion trajectories and levels of genomic alteration. In cases such as Perth *C. galerita*, where invasive populations retain a clear genetic affinity to a single native lineage and the *N_e_*:*N_c_* ratios are elevated, the risks of outbreeding depression or disruption of locally adapted gene complexes may be reduced.

Importantly, our comparative framework demonstrates that reliance on invasive populations as a conservation reservoir cannot be generalised across taxa or regions. If young enough, invasive populations that are admixed and inbred may still contain candidate individuals which remain uncompromised by these factors (e.g. Russello et al. 2021, Andersson et al. 2026). As such, invasive populations, like Hong Kong *C. sulphurea*, may not always be entirely devoid of conservation value. This reinforces the need for comprehensive genomic screening prior to translocation or rewilding. Each population must be evaluated on a case-by-case basis, integrating genomic data with ecological, behavioural, pathological and demographic considerations. Detections of diseases, deleterious mutations, pathogens and learned behaviours may serve as some additional factors in determining an invasive population’s suitability for translocations (Teixeira et al. 2007, Pérez et al. 2012, Hartley & Sainsbury 2017, Tetzlaff et al. 2019, Berger-Tal et al. 2020, Warne & Chamber 2023).

More broadly, our study underscores the value of whole-genome resequencing in disentangling the evolutionary and demographic histories of invasive populations. By integrating nuclear and mitochondrial data with the use of robust comparative-genomic methods, we provide a detailed picture of population structure, origin and genetic health that would not be achievable with more limited markers. Such approaches are increasingly essential in conservation, particularly when management decisions involve potential risks of genetic mixing or unintended ecological consequences. Our study encourages conservationists not to overlook invasive populations as a reservoir, but cautions against their blind use in restoration projects.

## ACKNOWLEDGEMENTS

Import and export of samples were conducted between CITES-registered institutions (ANWC no. AU 022; LKCNHM no. SG 002) under formal loan agreement (ANWC loan no. 2021-49), with a Singapore import permit granted by the Animal & Veterinary Service (licence no. 22IP000340). We thank the Australian National Wildlife Collection (ANWC; Christopher A. Wilson) for providing toepad samples and the Lee Kong Chian Natural History Museum, NUS (LKCNHM; Kelvin K.P. Lim) for logistical support in sample transfer. We also acknowledge the Finnish IT Centre for Scientific Computing (CSC) for access to high-performance computing resources. Funding was provided by the Wildlife Reserves Singapore Conservation Fund (C.D.), the Singapore National Research Foundation (NRF-NRFI07-2021-0008; F.E.R.) and the Hong Kong General Research Fund 2022/2023 (17108322 J.M.).

## DATA AVAILABILITY

Processing and analytical scripts are available from GitHub (github.com/AFSands/Genomic-Potential-of-Invasive-Parrot-Populations), while analytical inputs and outputs are available from the Dryad Digital Repository (REF; LINK – TO BE ADDED).

## REFERENCE

Alexander DH, Novembre J, Lange K. 2009. Fast model-based estimation of ancestry in unrelated individuals. Genome Res. 19(9):1655–1664.

Andersson AA, Sands AF, Reid K, Hains T, Momigliano P, Lee JG, Lee G, Rheindt FE, Merilä J, Dingle C. 2025. Museomics sheds light on evolutionary diversity in a critically endangered cockatoo species from Wallacea. Mol. Ecol. 34(23):p.e17616.

Andersson AA, Sands AF, Reid K, Hains T, Lee J, Rheindt FE, Merilä J, Dingle C 2026. Assessing the genetic health and conservation value of an introduced urban population of a critically endangered parrot. Evol. Appl. 19(5):p.e70245.

Attenborough D. 2018. Journeys to the other side of the world: Further adventures of a young naturalist. London (UK): Two Roads. pp. 432.

Badia-Boher JA, Hernández-Matías A, Viada C, Real J. 2022. Raptor reintroductions: Cost-effective alternatives to captive breeding. Anim. Conserv. 25(2):170–181.

Baker J, Harvey KJ, French K. 2014. Threats from introduced birds to native birds. Emu. 114(1):1–12.

BirdLife International. 2018. Cacatua galerita. The IUCN Red List of Threatened Species 2018: e.T22684781A131914971.

Beheregaray LB, Fitzpatrick SW, Whiteley AR, Anderson J, Sunnucks P. 2026. Genetic rescue: Latest advances and applications. Evol. Appl. 19(3):p.e70225.

Berger-Tal O, Blumstein DT, Swaisgood RR. 2020. Conservation translocations: A review of common difficulties and promising directions. Anim. Conserv. 23(2):121–131.

Brightsmith DJ, Biro C, Mendes HF, Woodman C. 2024. Free flight training as a tool for psittacine reintroductions. Birds. 5(3):522–542.

Bushnell B. 2014. BBMap: A fast, accurate, splice-aware aligner. Lawrence Berkeley National Laboratory. LBNL Report: LBNL-7065E. https://escholarship.org/uc/item/1h3515gn. Accessed June 2026.

Cahill AJ, Walker JS, Marsden SJ. 2006. Recovery within a population of the Critically Endangered Citron-crested Cockatoo *Cacatua sulphurea citrinocristata* in Indonesia after 10 years of international trade control. Oryx. 40(2):161–167.

Calzada Preston CE, Pruett-Jones S. 2021. The number and distribution of introduced and naturalized parrots. Diversity. 13(9):412.

Cameron M. 2007. Cockatoos. Collingwood: CSIRO Publishing.

Cardador L, Abellán P, Anadón JD, Carrete M, Tella JL. 2021. The world parrot trade. In: Pruett-Jones S, editor. Naturalized Parrots of the World: Distribution, Ecology, and Impacts of the World’s Most Colorful Colonizers. Princeton (USA): Princeton University Press. p. 13–21.

Cavill EL, Morales HE, Sun X, Westbury MV, van Oosterhout C, Accouche W, Zora A, Schulze MJ, Shah N, Adam PA, Brooke MDL. 2024. When birds of a feather flock together: Severe genomic erosion and the implications for genetic rescue in an endangered island passerine. Evol. Appl. 17(7):p.e13739.

Chang CC, Chow CC, Tellier LC, Vattikuti S, Purcell SM, Lee JJ. 2015. Second-generation PLINK: Rising to the challenge of larger and richer datasets. GigaScience. 4(1):s13742–015.

Clement M, Posada DCKA, Crandall KA. 2000. TCS: A computer program to estimate gene genealogies. Mol. Ecol. 9(10):1657–1659.

Comer S, Danks A, Berryman A, Cowen S, Burbidge AH, Smith GT. 2025. The role of conservation translocations in the recovery of the endangered Djimaalap/Noisy Scrub-bird (*Atrichornis clamosus*): From Two Peoples Bay Nature Reserve and back. Pac. Conserv. Biol. 31(3):PC25017.

Danecek P, Bonfield JK, Liddle J, Marshall J, Ohan V, Pollard MO, Whitwham A, Keane T, McCarthy SA, Davies RM, Li H. 2021. Twelve years of SAMtools and BCFtools. GigaScience. 10(2):giab008.

Department of Agriculture and Food Western Australia (DAFWA). 2001. Farm note 86/200: Sulphur-crested Cockatoo [Western Australia]. State Government Western Australia, Perth, Australia.

Dalton H. 2014. A Sulphur-crested Cockatoo in fifteenth-century Mantua: Rethinking symbols of sanctity and patterns of trade. Renaiss. Stud. 28(5):676–694.

Dalton H, Salo J, Niemelä P, Örmä S. 2018. Frederick II of Hohenstaufen’s Australasian cockatoo: Symbol of detente between East and West and evidence of the Ayyubids’ global reach. Parergon. 35(1):35–60.

Dunn OJ. 1964. Multiple comparisons using rank sums. Technometrics. 6:241–252.

Edelaar P, Roques S, Hobson EA, Gonçalves da Silva A, Avery ML, Russello MA, Senar JC, Wright TF, Carrete M, Tella JL. 2015. Shared genetic diversity across the global invasive range of the Monk Parakeet suggests a common restricted geographic origin and the possibility of convergent selection. Mol. Ecol. 24(9):2164–2176.

Faust LJ, Martínez TM, Parsons AW, White TH, Valentin R, Vélez-Valentín J, Ramos-Güivas B, Nelson SS, Lopez M. 2025. Assessing population viability and management strategies for species recovery of the critically endangered Puerto Rican Parrot. Anim. Conserv. 28(1):104–118.

Fitzpatrick BM, Johnson JR, Kump DK, Smith JJ, Voss SR, Shaffer HB. 2010. Rapid spread of invasive genes into a threatened native species. Proc. Natl. Acad. Sci. U.S.A. 107(8):3606–3610.

Gibson L, Yong DL. 2017. Saving two birds with one stone: Solving the quandary of introduced, threatened species. Front. Ecol. Environ. 15(1):35–41.

Harrisson KA, Pavlova A, Gonçalves da Silva A, Rose R, Bull JK, Lancaster ML, Murray N, Quin B, Menkhorst P, Magrath MJ, Sunnucks P. 2016. Scope for genetic rescue of an endangered subspecies though re-establishing natural gene flow with another subspecies. Mol. Ecol. 25(6):1242–1258.

Hartley M, Sainsbury A. 2017. Methods of disease risk analysis in wildlife translocations for conservation purposes. EcoHealth. 14(Suppl. 1):16–29.

Jackson H, Strubbe D, Tollington S, Prys-Jones R, Matthysen E, Groombridge JJ. 2015. Ancestral origins and invasion pathways in a globally invasive bird correlate with climate and influences from bird trade. Mol. Ecol, 24(16):4269–4285.

Jin X, Li R, Mou S, Cui Z, Li D. 2026. Wild vs. captive: A multidimensional review of biological differences and conservation implications. Front. Ecol. Evol. 14:p.1780453.

Jónsson H, Ginolhac A, Schubert M, Johnson PL, Orlando L. 2013. mapDamage2.0: Fast approximate Bayesian estimates of ancient DNA damage parameters. Bioinformatics. 29(13):1682–1684.

Kiacz S, Brightsmith DJ. 2021 Naturalized parrots: Conservation and research Opportunities. In: Pruett-Jones S, editor. Naturalized Parrots of the World: Distribution, Ecology, and Impacts of the World’s Most Colorful Colonizers. Princeton (USA): Princeton University Press. p. 71–86.

Korneliussen TS, Albrechtsen A, Nielsen R. 2014. ANGSD: Analysis of next generation sequencing data. BMC Bioinform. 15(1):356.

Kruskal WH, Wallis W A. (1952). Use of ranks in one-criterion variance analysis. J. Am. Stat. Assoc. 47:583–621.

Leigh JW, Bryant D. 2015. POPART: Full-feature software for haplotype network construction. Methods Ecol. Evol. 6(9):1110–1116.

Lewanski, AL, Linderoth T, Thompson G, Tringali A, Angell E, Bowman R, Fitzpatrick SW. 2025. Translocations contribute to population rescue in an imperilled woodpecker. Proc. Natl. Acad. Sci. U.S.A. 122(31):p.e2410946122.

Li H, Durbin R. 2010. Fast and accurate long-read alignment with Burrows–Wheeler transform. Bioinformatics. 26(5):589–595.

Li H, Handsaker B, Wysoker A, Fennell T, Ruan J, Homer N, Marth G, Abecasis G, Durbin R, 1000 Genome Project Data Processing Subgroup. 2009. The sequence alignment/map format and SAMtools. Bioinformatics. 25(16):2078–2079.

Minh BQ, Schmidt HA, Chernomor O, Schrempf D, Woodhams MD, Von Haeseler A, Lanfear R. 2020. IQ-TREE 2: New models and efficient methods for phylogenetic inference in the genomic era. Mol. Biol. Evol. 37(5):1530–1534.

Miskelly CM, Powlesland RG. 2013. Conservation translocations of New Zealand birds, 1863–2012. Notornis. 60(1):3–28.

Momigliano P, Florin AB, Merilä J. 2021. Biases in demographic modeling affect our understanding of recent divergence. Mol. Biol. Evol. 38(7):2967–2985.

Moon, D. 2013. A study of the spatial dynamics of some introduced avian species in the southwest region of Western Australia. PhD thesis, Edith Cowan University, Perth, Australia.

Moritz C. 1994. Defining ‘evolutionarily significant units’ for conservation. Trends Ecol. Evol. 9(10):373–375.

Mulawka EJ. 2014. The Cockatoos: A complete guide to the 21 species. Jefferson (USA): McFarland & Company Inc. pp. 286

Okonechnikov K, Conesa A, García-Alcalde F. 2016. Qualimap 2: Advanced multi-sample quality control for high-throughput sequencing data. Bioinformatics. 32(2):292–294.

Ortiz-Catedral L, Kearvell JC, Hauber ME, Brunton DH. 2010. Breeding biology of the critically endangered Malherbe’s Parakeet on Maud Island, New Zealand, following the release of captive-bred individuals. Aust. J. Zool. 57(6):433–439.

Pérez I, Anadón JD, Díaz M, Nicola GG, Tella JL, Giménez A. 2012. What is wrong with current translocations? A review and a decision-making proposal. Front. Ecol. Environ. 10(9):494–501.

Purchase C, Lugarini C, Purchase C, Ferreira A, Vercillo UE, Stafford ML, White TH. 2024. Reintroduction of the extinct-in-the-wild Spix’s Macaw (*Cyanopsitta spixii*) in the Caatinga Forest Domain of Brazil. Diversity. 16(2):p.80.

Richardson DM, Pyšek P, Carlton JT. 2011. A compendium of essential concepts and terminology in invasion ecology. In: Richardson DM, editor. Fifty years of invasion ecology: The legacy of Charles Elton. Chichester (UK): Blackwell Publishing Ltd. p. 409–420.

Rogers AM, Kark S. 2021. Australia’s urban cavity nesters and introduced parrots: Patterns, processes, and impact. In: Pruett-Jones S, editor. Naturalized Parrots of the World: Distribution, Ecology, and Impacts of the World’s Most Colorful Colonizers. Princeton (USA): Princeton University Press. p. 277–292.

Rowley I, Boesman PFD. 2020. Little Corella (*Cacatua sanguinea*), version 1.0. In: del Hoyo J, Elliott A, Sargatal J, Christie DA, de Juana E, editors. Birds of the World. Ithaca (USA): Cornell Lab of Ornithology.

Rowley I, Bonan Barfull A, Boesman PFD. 2020b. Long-billed Corella (*Cacatua tenuirostris*), version 1.0. In: del Hoyo J, Elliott A, Sargatal J, Christie DA, de Juana E, editors. Birds of the World. Ithaca (USA): Cornell Lab of Ornithology.

Rowley I, Kirwan GM, Boesman PFD. 2020a. Sulphur-crested Cockatoo (*Cacatua galerita*), version 1.0. In: del Hoyo J, Elliott A, Sargatal J, Christie DA, de Juana E, editors. Birds of the World. Ithaca (USA): Cornell Lab of Ornithology.

Rowley I, Kirwan GM, Boland KC. 2025. Salmon-crested Cockatoo (*Cacatua moluccensis*), version 1.1. In: del Hoyo J, Elliott A, Sargatal J, Christie DA, de Juana E, Smith MG, editors. Birds of the World. Ithaca (USA): Cornell Lab of Ornithology.

Rowley I, Sharpe CJ, Boesman PFD, Kirwan GM. 2024. Yellow-crested Cockatoo (*Cacatua sulphurea*), version 1.2. In: del Hoyo J, Elliott A, Sargatal J, Christie DA, de Juana E, editors. Birds of the World. Ithaca (USA): Cornell Lab of Ornithology.

Russello MA, Smith-Vidaurre G, Wright TF. 2021. Genetics of invasive parrot populations. In: Pruett-Jones S, editor. Naturalized Parrots of the World: Distribution, Ecology, and Impacts of the World’s Most Colorful Colonizers. Princeton (USA): Princeton University Press. p. 54–70.

Sands AF, Andersson AAL, Lee GW, Hains T, Joseph L, Reid K, Dingle C, Rheindt FE, Merilä J. 2026. Historical DNA untangles the evolutionary history and intraspecific diversity of the Triton Cockatoo (*Cacatua triton*) across Melanesia. Available at SSRN 6753813.

Sands AF, Andersson AAL, Reid K, Hains T, Joseph L, Drew A, Mason IJ, Rheindt FE, Dingle C, Merilä J. 2024. Genomic and acoustic biogeography of the iconic Sulphur-crested Cockatoo clarifies species limits and patterns of intraspecific diversity. Mol. Biol. Evol. 41(11):msae222.

Santiago E, Köpke C, Caballero A. 2025. Accounting for population structure and data quality in demographic inference with linkage disequilibrium methods. Nat. Commun. 16(1):p.6054.

Schubert M, Lindgreen S, Orlando L. 2016. AdapterRemoval v2: Rapid adapter trimming, identification, and read merging. BMC Res. Notes. 9(1):88.

Teixeira CP, De Azevedo CS, Mendl M, Cipreste CF, Young RJ. 2007. Revisiting translocation and reintroduction programmes: The importance of considering stress. Anim. Behav. 73(1):1–13.

Tetzlaff SJ, Sperry JH, DeGregorio BA. 2019. Effects of antipredator training, environmental enrichment, and soft release on wildlife translocations: A review and meta-analysis. Biol. Conserv. 236:324–331.

Vilarta MR, Gondim MFN, de Moraes TT, Furtado M, Gonçalves AA, Silveira LF. 2025. The influence of intrinsic factors and release trials on site fidelity and dispersal of reintroduced Golden Parakeets (*Guaruba guarouba*, Aves, Psittacidae). Diversity. 17(5):p.364.

Waldon AC (ed.). 1973. Sulphur-crested Cockatoos at Pinjarra. State Wildlife Advisory News Service Vol. 4 Issue 2. Perth (AUS): Department of Fisheries and Fauna, Western Australia. p. 40.

Warne RK, Chaber AL. 2023. Assessing disease risks in wildlife translocation projects: A comprehensive review of disease incidents. Animals. 13(21):p.3379.

Wingett SW, Andrews S. 2018. FastQ Screen: A tool for multi-genome mapping and quality control. F1000Research. 7:1338.

Zein MSA, Haryoko T, Fitriana YS, Sulistyadi E, Prawiradilaga DM. 2017. Aplikasi kajian DNA molekuler dan fenotipik pada program pelepasliaran burung kakatua. J. Biol. Indones. 13(1):157–169.

